# Adult nutrition influences the structural integrity of weapon spines in a fighting insect

**DOI:** 10.64898/2026.12.07.771996

**Authors:** Christina M. Salerno, Giovanna Avellar Figueredo, Walter Federle, Christine W. Miller

## Abstract

1. Larger mechanical weapons in animals are often assumed to confer a competitive advantage; however, their effectiveness may depend less on size itself than on the functional traits that covary with size. Yet, the functional attributes of animal weapons and the factors influencing their integrity have often been ignored.
2. We focused on the structural integrity of the femoral spines of male *Narnia femorata*, an insect that uses these spines as offensive weapons during male–male contests. We tested males at different ages in early adulthood to determine how the ability of spines to withstand applied compressive force without buckling (fracture force hereafter) changed during this crucial period when males begin to fight for territories. These males were reared on three ecologically relevant diets, also allowing us to examine how nutrition affected the fracture force of spines. Importantly, external weapon size does not change in adulthood in insects, so any differences observed were not due to differences in size, but rather the quality and thickness of spine cuticle.
3. We found that spine strength increased over early adulthood. The older males (28 days post-adult molt) possessed stronger spines, withstanding 1.66-times greater fracture force than younger males (8-16 days post-adult molt). The quality of nutrition also affected weapon integrity. Those raised on the highest quality diet withstood 2.5-times greater fracture forces than those on the lowest-quality diet. We found no evidence of an interactive effect of nutrition and age; the effect of nutrition on weapon integrity did not change as males aged. Interestingly, though, the relationship between body size and weapon strength varied with nutrition, confirming our expectation that size is an incomplete predictor of weapon quality.
4. These findings demonstrate that the structural integrity of permanent weapons can change with age, even when weapon size is invariant. Further, we established that spines, as a major contact point during aggressive male-male battles, are affected by the quality of nutrition available even after the adult molt. We encourage other researchers to consider how weapons are used and how they need to perform during battle. Functional perspectives may reveal important variation in weapon quality that may be overlooked by traditional morphological measures.

## INTRODUCTION

Sexually selected weapons are used across tens of thousands of species to compete for possible matings and subsequent fertilizations. The growth, size, and attributes of mechanical weapons are frequently associated with positive contest outcomes (Palaoro & Peixoto, 2022). Thus, it is surprising how common weapon failure is in natural populations. For example, 82% of male tule elk (Johnson et al., 2005), 50% of river shrimp (Rojas et al., 2012), and 25% of fiddler crabs (Jones, 1980) show evidence of injury or even complete loss of their sexually selected weapons. Structural failure can reduce fighting ability, impair access to mates, and potentially require costly repair or regeneration (Lane & McCullough, 2025). Surprisingly, few studies have addressed the factors that affect the structural integrity of weapons.

Understanding why some mechanical weapons resist failure while others break requires identifying the underlying factors that shape weapon construction and maintenance. Weapon development and performance can be shaped by multiple aspects of an individual’s condition and developmental environment (Emlen, 2008). Among these factors, age and nutrition, even in adulthood, are particularly relevant because they can influence the growth, maintenance and somatic tissue repair (Metcalfe & Monaghan, 2001; Monaghan et al., 2008). Consequently, they should contribute meaningfully to differences in weapon performance among individuals. Age-related changes in tissue structure may alter mechanical properties over time, while variation in nutritional conditions should constrain investment in costly structures. Considering these factors simultaneously therefore provides an opportunity to determine whether variation in weapon integrity reflects differences associated with age, nutritional environment, or both, and whether nutritional conditions modify age-related changes in weapon performance.

Prior research examining age-related changes in weapon structure has been taxonomically limited and largely disconnected from the functional role of weapons during contests. Most evidence for age-related changes in weapon quality comes from cervids, wherein antlers are regenerated annually and exhibit pronounced ontogenetic changes as males mature before declining in growth and condition later in life (Rössner et al., 2021). Very few studies have addressed whether age influences the structural integrity of weapons across other taxa, particularly those groups with nonregenerative weapons. This is notable as nonregenerative weapons comprise most weapons in the animal kingdom (Lane & McCullough, 2025) and damage can lead to negative consequences that can last a lifetime (Peixoto & Machado, 2025). Studies are needed to understand the degree to which the structural integrity of sexually selected weapons changes in early adulthood during the period when individuals start fighting over access to mates (see also McEvoy et al., 2025). Due to the inherent nature of nonregenerative weapons, any variation in the structural integrity of weapons throughout early adulthood should have cascading effects on contest outcomes and fitness. Understanding how weapons change during this period is essential for understanding the risks and costs associated with early life contests.

Age is not the only factor expected to affect the performance of animal weapons. The environmental conditions experienced during development and adulthood can likewise shape their construction and maintenance. Nutritional conditions are particularly important because the quantity and quality of available resources can vary substantially across space and time, especially in seasonal environments where animals encounter different nutritional conditions as they grow and mature. Moreover, nutritional requirements change across life stages, such that the nutrients required for growth, maintenance, and reproduction may differ across an individual’s lifetime (Simpson & Raubenheimer, 2012). Nutritional quality consequently has important effects on fundamental life-history processes, including growth, reproduction, and survival (Allen & Ullrey, 2004), and sexually selected traits such as weapons can be condition-dependent (Andersson, 1982; Johnstone et al., 2009). Indeed, nutritional variation has been shown to influence weapon morphology and mechanical properties across taxa, including antler growth and breakage in cervids (Johnson et al., 2007; Landete-Castillejos et al., 2010; Ny et al., 2020) and weapon morphology, cuticular properties, and injury resistance in coreid insects (Greenway et al., 2026; Miller et al., 2016; Woodman et al., 2021). Nutrition may therefore represent an important determinant of weapon structural integrity and, consequently, of an individual’s ability to withstand the mechanical demands of contests (Lane & McCullough, 2025).

Taken together, the available evidence suggests that both age and nutrition have the potential to shape weapon structural integrity, yet their combined effects are largely unknown. Here we use the leaf-footed cactus bug, *Narnia femorata* Stål, 1892 (Hemiptera: Coreidae) to test how age and nutrition influence the structural integrity of an offensive weapon. Male *N. femorata* use their enlarged spiny hindlegs as weapons to grapple with other males for access to territories on prickly pear cacti, and males that win contests have enhanced access to females (Emberts et al., 2018; Figure 1a). Further, males who lose their sexually selected weapons via autotomy are more likely to lose contests, highlighting the importance of these structures in securing fitness benefits (Emberts et al., 2018). The hindlegs have two rows of sharp, spiny cuticular extensions on the femur (Baranowski & Slater, 1986; Figure 1b and c) that males use to forcefully squeeze others, pressing these sharp spines into the body and often causing injury (Li and Miller, 2025). Male *N. femorata* reach reproductive age around 14 days post-adult molt (Boothroyd, *unpublished data*) with peak reproductive and activity levels occurring at 21 days post-adult molt (Allen et al., 2018). Males have been observed engaging in contests as early as three days post-adult molt, and males can live more than 192 days in the lab as adults (Boothroyd, *unpublished data*; Yan, *unpublished data*). Because males begin using their weapons before reaching peak reproductive activity and may continue competing for months thereafter, their weapons are exposed to repeated mechanical loading across a substantial portion of adulthood. Age-related changes in weapon integrity may therefore have important consequences for the ability of males to continue using these structures effectively during contests.

**Figure 1:**
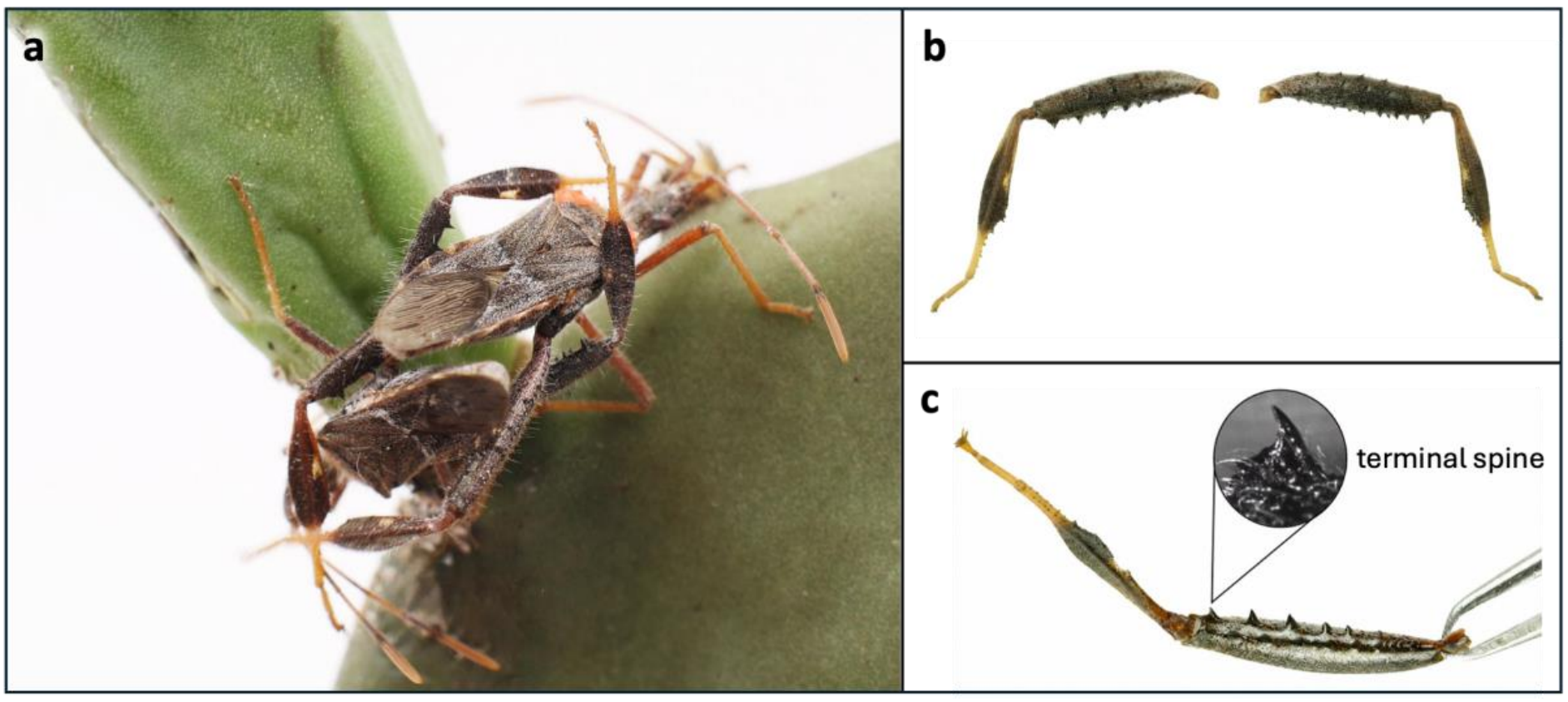
(a) Two male *Narnia femorata* engaging in male-male competition on a cactus fruit. Males will grapple end-to-end using their enlarged, spiny hindlegs, frequently squeezing their sharp spines into the abdomen of rivals. Photograph by Christine Miller. (b) Lateral view of N. *femorata* enlarged spiny hind legs (c) Ventral view of a single hind leg including the two rows of spines and highlighting the terminal spine. The terminal spine is the largest of the spines and closest to the tibial joint.

It is well known that *N. femorata* experiences measurable phenotypic consequences from natural changes in nutrition (Allen et al., 2021; Cirino & Miller, 2017; Cirino et al., 2022; Gillespie et al., 2014; Greenway et al., 2026; Joseph et al., 2016; Miller et al., 2016; Nolen et al., 2017; Sasson et al., 2016; Wilner et al., 2020; Woodman et al., 2021). *N. femorata* fight and mate on prickly pear cacti and feed on their fruits. Prickly pear fruits undergo dynamic changes in nutrition as the cacti reproductive season progresses. In North Central Florida, they flower from April-June. Prickly pear fruits generally undergo distinct internal changes for 50 - 80 days post-flowering (Barbera et al., 1992) in which the core of the fruit expands outward as it ripens. *N. femorata* use their straw-like mouthparts to feed on the core of fruit throughout the year (Allen & Miller, 2017; Allen et al., 2021), with nutritional changes affecting morphological traits including body size, femur size, and testes mass (Miller et al., 2016; Sasson et al., 2016). Ultimately, mature fruit are grazed by herbivores or drop from the cacti in the fall, leaving *N. femorata* with a low-quality diet associated with the lack of access to fruit. Thus*, N. femorata* face a dynamic and variable nutritional environment that impose different selective pressures throughout the reproductive season.

Seasonal variation in nutrition has profound effects on the cuticular development of *N. femorata*. Males on a high-quality diet develop 4.4 times greater injury resistance of the femur (Woodman et al., 2021), a change at least in part due to increased cuticle thickness (Greenway et al., 2026). Cuticular development is not determined by nutrition alone; it also changes with ontogeny. Like other hemimetabolous insects (Tsao & Richards, 1952; Wigglesworth, 1948), *N. femorata* continuously lay down layers of cuticle throughout early adulthood. Consequently, cuticular structure may reflect both the nutritional environment experienced by an individual and the time available for continued cuticle deposition. Older males are therefore expected to have accumulated more layers of cuticle than younger males, a pattern that has even been used to estimate age in insects (Neville, 1965, 1983; Schlein & Gratz, 1972; van Meer at al., 2026; Zuk 1987). Together, this suggests that both nutrition and age have the potential to shape cuticular development and, ultimately, weapon structural integrity. However, previous work in *N. femorata* had been limited to cuticular development and injury resistance of defensive weapon characteristics. Because male *N. femorata* forcibly press the sharp femoral spines into opponents during male-male contests (Figure 1a and b), spine integrity is highly relevant to fighting performance.

*N. femorata* provides a particularly tractable system for testing how age and nutrition have the integrity of an offensive weapon. First, this species is readily reared under controlled conditions, allowing ecologically relevant diets to be experimentally manipulated, with documented effects on weapon morphology and cuticle (Greenway et al., 2026; Woodman et al., 2021). Second, the femoral spines can be tested directly under the type of mechanical loading they experience during contests by quantifying the force required to cause structural failure. This functional approach addresses an important gap in our understanding of weapon integrity. Although studies of weapon damage and performance span a diverse range of taxa, experimentally testing the mechanical properties of weapons under ecologically relevant loading conditions can be logistically challenging, particularly in large or inaccessible species (e.g. cervids). *N. femorata,* therefore, provides an opportunity to experimentally link variation in age and nutrition to the functional performance of an offensive weapon, offering insight into how ecological and ontogenetic factors shape the ability of weapons to withstand the mechanical demands of combat.

Here we varied the seasonally dynamic, natural diet of *N. femorata* males across pre- and peak-reproductive ages to test how age and nutritional variation influence the maximum compressive load a spine can withstand before fracture (fracture force hereafter). Overall, we predicted that age and nutrition would decouple weapon size from weapon performance, jointly shaping weapon integrity. Specifically, we predicted that spine failure resistance would increase with age, with mature males exhibiting greater structural integrity than younger individuals, consistent with age-related increases in cuticle deposition and functional changes in weapon performance during maturation. We also predicted that males reared on higher-quality diets would produce spines that withstand greater fracture force than males reared on lower-quality diets.

## METHODOLOGY

### Insect and plant phenology

*Narnia femorata* Stål, 1892 (Hemiptera: Coreidae) in North Central Florida live on the native prickly pear cactus, *Opuntia mesacantha* ssp. *lata* and feed on their fruit. Throughout the life cycle of *N. femorata*, *O. mesacantha* fruit undergo distinct phenological changes and the nutritional environment experienced by *N. femorata* is continuously changing. For our experiment we categorized this variable diet into three distinct conditions: 1) low-quality, early-season fruit (< 50 days post-flowering; early-season), 2) high-quality, mature fruit (> 80 days post-flowering; peak-season), and 3) low-quality, no fruit available in adulthood following access to mature fruit in the juvenile stage (late-season). These conditions reflect the natural variation in resource availability encountered by this population of *N. femorata* throughout their breeding season (April – November).

### Insect and plant collection and husbandry

The insects used in this study were drawn from a lab colony based on Texas, Florida, and Arizona genetic lines of *N. femorata*, and approximately the 6^th^ generation. The colony was housed across six 10-gallon glass terraria (50cm x 30cm x 25cm), and individuals were rotated among the terraria frequently to maximize gene flow. We kept the colony in a 14:10-hour light cycle, 30.5°C, 65% humidity rearing room. *N. femorata* readily reproduced in our rearing conditions and this laboratory colony supported multiple experiments. We collected all *O. mesacantha* pads with attached fruit from the same location in North Central Florida (Etoniah Creek State Forest, 29°44’37.9”N 81°49’51.2”W). Cactus pads used for the peak and late-season treatments were collected in late summer/early fall of 2023. We planted single cactus pads in a plastic container with soil, and cacti were housed in a greenhouse until rooted. Mature fruits naturally fall off the pads during the winter months, and these were collected and stored in 5°C as food for later diet manipulations. Early-season fruit cactus pads were collected from the field at the start of the flowering season in early April 2024. Pads with two or more flowering buds were collected and pads were individually labelled with the date to track age post-flowering.

### Dietary manipulations

We randomly assigned clutches of 6-10 juveniles to one of the three dietary conditions: early-season, peak-season, and late-season, with peak-season expected to provide the best diet for these insects. Clutches assigned to the early-season diet were housed on a potted cactus pad with at least two attached fruits that were less than 50 days post-flowering. Clutches assigned to the peak-season and late-season diets were housed on a potted fruitless cactus pad with one loose mature fruit. When juveniles reached the 5^th^ instar, they were separated from their clutch to an individual cup with the same conditions. We monitored 5^th^ instars daily for newly molted adults and chose only the males for further study. When late-season adult males molted, we removed the mature fruit to represent the natural period in the wild when mature fruit is grazed or dropped, and quality nutrition is no longer available. Peak-season and early-season individuals remained in the same conditions once molted into adulthood. All adults were checked daily for survival and quality of cactus pad and fruit (if applicable). We moved early-season adults to a younger early-season fruit cactus pad when their fruit reached 50 days post-flowering to ensure all individuals only had access to fruit less than 50 days old. We sampled males 8 days after molting (early-season: n=8; peak-season: n=7; late-season: n=6), 16 days after molting (early-season: n=7; peak-season: n=8; late-season: n=7), and 28 days after molting (early-season: n=7; peak-season: n=7; late-season: n=8) to address the effects of age on spine fracture force. We chose these ages as they represent pre- and post-peak reproductive age and activity in *N. femorata*, which occurs approximately 14-21 days after their final molt (Allen et al., 2018; Boothroyd *unpublished data*). Thus individuals 8- and 16-days after molting represent “young” males, and individuals 28 days post-molt represent “mature” males in subsequent analyses.

### Morphometry

Insects were cold-euthanized at −20°C 8-28 days after their final molt and stored in 1.5mL microcentrifuge tubes. We then removed the right hind leg from each euthanized male by carefully cutting the joint (coxa) with micro scissors to prevent any damage to the femur. We then photographed each insect’s body and right hind leg next to a scale bar using a digital camera. The right hind leg was stored in a separate, labeled tube and returned to the −20°C freezer until spine force testing. We completed this procedure one individual at a time, with each sample spending less than three minutes out of the freezer. Our metric of body size was the width of the pronotum, which is a common metric in insects and in this species (e.g., Allen & Miller, 2017; Gillespie et al., 2014; Hunt & Simmons, 2000; Martini et al., 2014; Rauter & Moore, 2002). Body size measurements were performed with ImageJ, v.1.54g (Schneider et al., 2012). Morphological measurements were taken blind to treatment.

### Spine fracture resistance

Our goal was to evaluate the structural integrity of a major contact point of the weapon that is used aggressively during contests. We did this by examining the force that the distal spine could withstand before fracture. On the two rows of spines on the femur, the distal spines nearest the tibia are the largest, and this study focuses on the anterior distal terminal spine (Figure 1c).

Fresh insect specimens were frozen at -20°C and transported for one day (<24 h) using a foam cooler containing dry ice, insulated with a thermal freezer bag. Specimens were thawed 5 minutes before the measurements. To prepare samples for testing, we cut the tibia below the femur-tibia joint using micro scissors. We then trimmed the inner (posterior) distal spine of the femur using micro scissors under a dissecting microscope to ensure that the spine did not interfere with the force measurement on the anterior distal spine. Once the posterior spine was trimmed, we mounted the femur ventral side up (so that the spine was exposed) on a cylindrical steel rod using UV glue. The glue was cured using a UV light box for 30 seconds.

The cylindrical rod was mounted horizontally on a micromanipulator and positioned so that the tip of the femoral spine was directly below a stiff metal beam (2 mm width) attached to the end of a force transducer. The force transducer consisted of a bending beam with two 350-Ω foil strain gauges in a half-bridge configuration (spring constant 1950 N/m, noise level <0.7 mN). The force transducer was mounted on a motor stage controlled by a custom-written Labview program. For a measurement, the motor moved the force transducer down at a velocity of 50 µm/s so that the metal beam touched the spine tip and compressed the spine along its axis. A camera (DMK 33UP1300, Imaging Source GmbH, Germany) placed perpendicular to the force transducer recorded the spine crushing from the side (Figure 2); the camera was triggered by the Labview program to synchronize it with the force recordings. Each spine sample was crushed once, resulting in a force trace with a peak (when the spine broke), followed by a further increase up to the maximum beam displacement. The peak represents the spine breaking force. The force transducer was re-calibrated to ensure accuracy after every ten samples.

**Figure 2:**
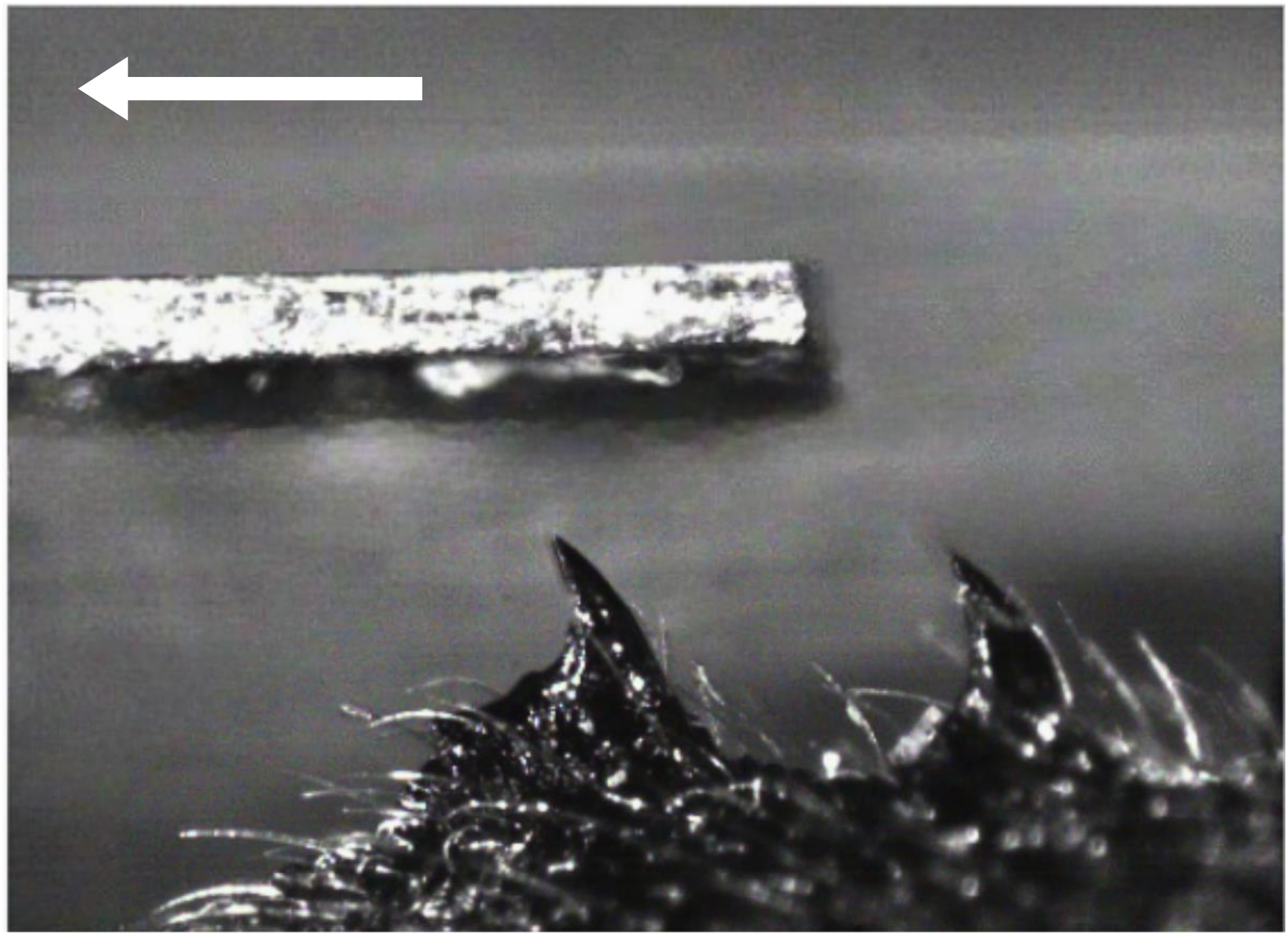
Close-up lateral view of the terminal spine (and secondary spine) in the force transducer set-up. The rectangular metal beam above the spine was programmed to move downward at a constant speed and duration while recording the force exerted on the terminal spine. The white arrow points distally, towards the tibia and tarsi.

The data were analyzed using a custom-written routine in MATLAB R2022b (MathWorks, Natick, MA) in which the force trace and the synchronized video were lined up to measure spine compression (spine height before compression minus spine height at the peak) and spine breaking force.

In some instances (ten samples total), the spine did not break suddenly but gradually, so that we observed not a distinct peak but a steady increase in force during the compression. These spines were also considered in the analysis, as they had also been broken by the force applied and did not return to their original position once the load was removed. For these individuals, we first inspected each video to determine if the fracture was visible but was too slow to generate a peak on the force trace. If this was the case, we determined the time of fracture to the nearest 0.05 second and measured the force acting at that moment using MATLAB. For the remaining samples (for which we could not determine a clear point of fracture), we estimated the breaking force by first calculating the average relative compression (spine compressed / original spine height) at the point of fracture of all the spikes with a visible force peak. By measuring the compression of the “no peak” spine at an arbitrary time point during the linear loading phase, we then linearly interpolated the time at which the spine had reached this average relative spine compression. The force at that time was used as an estimate of the maximum fracture force.

### Statistical analyses

| **Scale of inference** | **Scale at which the factor of interest is applied** | **Number of replicates at the appropriate scale** |
|---|---|---|
| Individual males | Individual (nutritional treatment from fifth instar onward) | Early-season: 22; peak-season: 22; late-season: 21 |
| Individual males | Individual (age at testing) | 8 days: 21; 16 days: 22; 28 days: 22 |
| Individual males | Individual (body size; continuous covariate) | 65 |

All statistical analyses were performed in R v. 4.5.2. We first examined the effects of diet, age, and body size on the maximum fracture force a spine could withstand before fracture using a linear model, with maximum fracture force as the response variable, and diet, age, and pronotum width as explanatory variables. Maximum fracture force and pronotum width were both log-transformed prior to analysis. Age was treated as a three-level categorical variable (8, 16 and 28 days post-adult molt), allowing us to examine age-related differences in spine failure resistance without assuming a particular trajectory of change across adulthood. We adopted an *a priori* backward elimination procedure (Hardy & Field, 1998), whereby interaction terms with *p* > 0.10 were removed. Our initial model included all main effects and the two-way interactions between diet and age and between diet and body size. We found no evidence of an interaction between diet and age on maximum fracture force (F₄,₅_3_ = 0.57, *p* = 0.685). Our final model therefore included the main effects of diet, age and body size and the interaction between diet and body size. To test our *a priori* prediction that mature males possess spines capable of withstanding greater fracture forces than younger males, we conducted a planned contrast comparing the estimated marginal mean of males at 28 days post-adult molt (mature) with the average of those at 8 and 16 days post-adult molt (young). Estimated marginal means were derived from the final model using the *emmeans* package (Lenth & Piaskowski, 2026), with contrast weights of −0.5, −0.5 and 1 assigned to days 8, 16 and 28, respectively. This approach gave equal weight to the two younger age groups while retaining age-specific variation in the model, allowing us to directly test our prediction regarding reproductive maturity without assuming that spine failure resistance was equivalent between the two younger ages.

## RESULTS

We found a strikingly large range in the force that hind-leg spines could withstand – from 9.41 mN to 622.30 mN, representing a 66.13-fold difference among individuals. As expected, insects provided the early-season diet during development molted into smaller adults than those on the peak- and late-season treatments (ANOVA: F_2,62_ = 49.96, *p* < 0.001). Insects in both the peak- and late-season treatments had high-quality juvenile developmental diets; for these two treatments, diet manipulations took place only after adult eclosion when external adult body size had already been determined for life. We found that the spines of larger insects were able to withstand greater force than those of smaller insects (Figure 4; Table 1).

**Table 1:** Analysis of variance (ANOVA) for the effects of diet, log body size (pronotum width), age, and their interaction on log-transformed fracture force (mN).

|  | *df* | *Sum sq* | *Mean sq* | *F-value* | *p-value* |
|---|---|---|---|---|---|
| diet | 2 | 11.71 | 5.85 | 16.10 | < 0.001 |
| log body size | 1 | 4.44 | 4.44 | 12.20 | < 0.001 |
| age | 2 | 6.78 | 3.39 | 9.32 | < 0.001 |
| diet x log body size | 2 | 4.49 | 2.25 | 6.18 | 0.004 |
| residuals | 57 | 20.72 | 0.36 |  |  |

Age affected spine performance. Our results revealed that the spines of mature adult males exhibited 1.66-fold greater spine failure resistance than younger males, when adjusting for other effects (*a priori* contrast: estimate = 0.658 ± 0.168 SE, t_57_ = 3.92, *p* = 0.0002; Figure 3). Nutrition also affected spine performance. At the mean body size, the insects provided the peak-season diet withstood 2.2 and 2.9-times greater force than those in the late and early-season diets, respectively. Notably, as body sizes increased, those raised on the late-season diet showed relatively little increase in force compared to those raised on the early and peak-season diets (body size x treatment interaction; Table 1; Figure 4). We did not detect an interactive relationship between age and diet on maximum fracture force (age x nutrition interaction: (F₄,₅_3_ = 0.57, *p* = 0.685).

**Figure 3:**
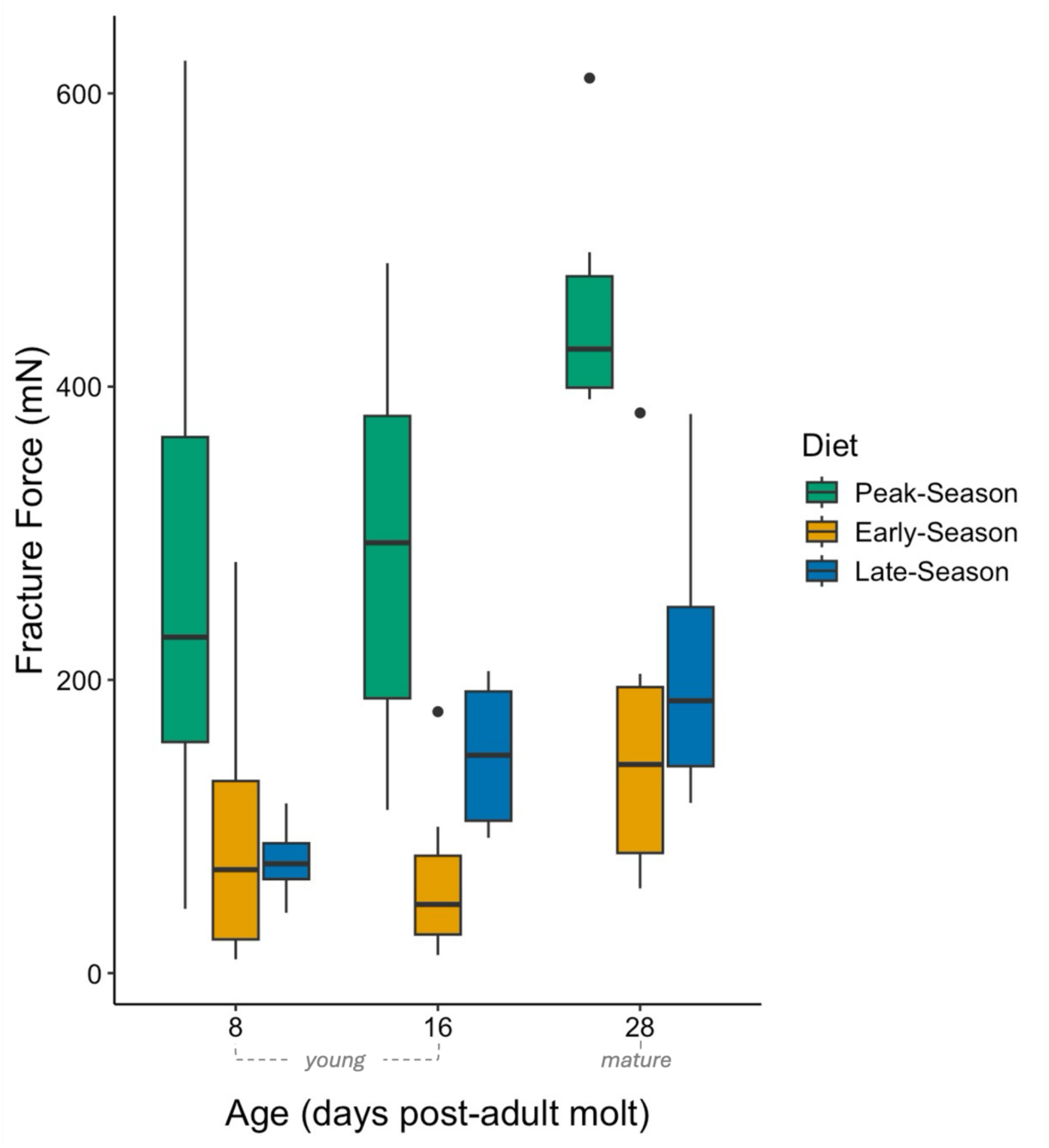
A boxplot depicting the impact of age (8,16- and 28-days post-adult molt) and nutrition (peak-season, early-season, late-season) on the fracture force (mN) the terminal spine could withstand before failure. We compared ecologically relevant ages by grouping ages 8 and 16 together to represent “young” males and contrasted with age 28 to represent “mature” males. Male *N. femorata* reach sexual maturity by 14 days post-adult molt. By grouping together males ages 8 and 16, we capture the time-period early in life as they start to fight and compared it with mature males well after sexual maturity has developed. We found that the spines of mature adult males withstood more fracture force than the spines of younger males.

**Figure 4:**
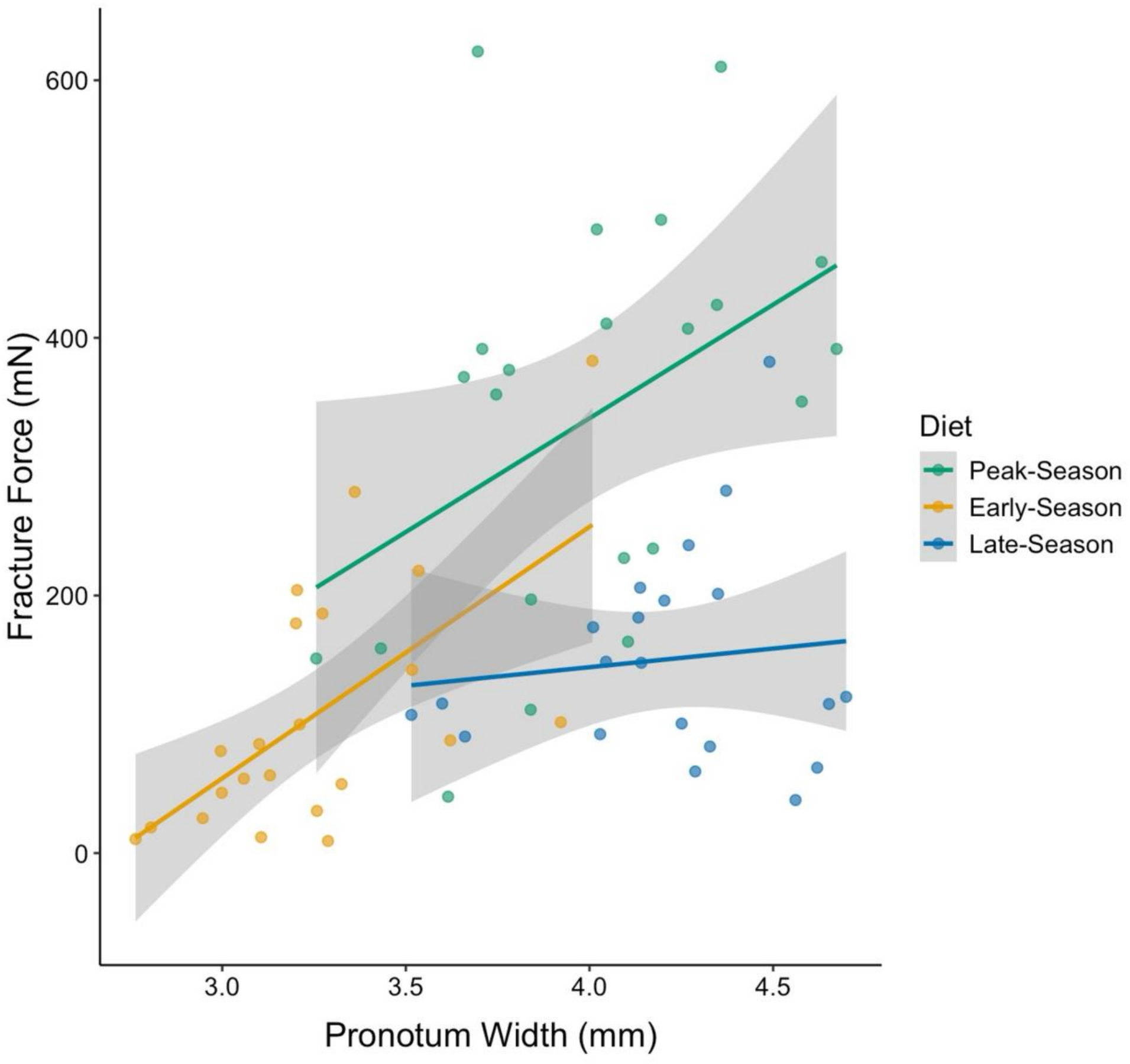
Relationship between pronotum width (mm) and fracture force (mN) in males across diet treatment. Pronotum width is a common proxy for growth, size, and attributes for body size in *N. femorata* (Gillespie et al., 2014; Allen & Miller, 2017). Points represent individual observations and lines show fitted linear regressions for each diet, peak-season, early-season, and late-season. Shaded areas represent the 95% confidence interval around the fitted linear regression lines. Overall, the spines of larger insects were able to withstand greater fracture force than those of smaller insects

## DISCUSSION

Sexually selected mechanical weapons are often treated as relatively fixed morphological traits, with much research emphasizing their size as predictors of contest performance. Yet weapons are dynamic biological structures that must be constructed and maintained to withstand the mechanical demands of combat. Their functional performance may therefore change throughout an individual’s life as the physiological state and environmental conditions change. Despite the prevalence and potential costs of weapon damage, we have a limited understanding of how the structural integrity of permanent weapons changes across adulthood, and how ecological conditions shape this variation. Here, we show that the mechanical performance of a permanent offensive weapon varies with both age and nutrition, demonstrating that weapon integrity is not simply a fixed endpoint of juvenile development, but a functional trait that can continue to change throughout an individual’s early adult life.

Our results show that mature *N. femorata* males possessed femoral spines that withstood 1.66 times greater fracture force relative to those spines of younger adults, even after accounting for differences in body size and diet. This age-related increase in fracture force indicates that although weapon size and shape are fixed at the final molt, weapon integrity can continue to develop during the period when males begin competing for reproductive opportunities. Continued cuticle deposition during adulthood provides a likely mechanism for this pattern. Although we did not directly measure age-related changes in cuticle deposition here, this pattern is consistent with previous evidence that adult *N. femorata* continue depositing layers of endocuticle after molting (Greenway et al., 2026) and supports the idea that insects can modify their cuticle, and thus weapon integrity, throughout early adult life when environmental conditions are favorable.

This continued development of weapon integrity may have important consequences for male-male contests. Previous work has shown that *N. femorata* cuticle from ventral abdomen requires between 0.80 and 149.10 mN of force to penetrate with a needle the size of a femoral spine (Greenway et al., 2026). The aggressive squeeze forces of live males have been documented up to 116.38 mN (Yan, *unpublished data*). Here we found that the force required to fracture femoral spines ranged from 9.41(8-day old male) to 622.30 mN (28-day old male), representing a 66-fold difference in mechanical resistance among individuals. Altogether, these numbers start to paint a picture of the vulnerabilities of both the bodies and the hind leg weapons of these insects. For example, many male weapon spines may be vulnerable to structural failure when used against robust opponents. Indeed, we have witnessed a spine from a male reared on low-quality diets failing structurally when pressed up against the body wall of individual reared under high-quality conditions (Supplementary Video 1b).

*N. femorata* males have been observed fighting in laboratory conditions only a few days after the adult molt, as many as two weeks before reaching peak reproductive activity (Allen et al., 2018; Boothroyd, *unpublished data*). If young males possess mechanically weaker weapons, early contests may therefore be undertaken with weapons that are less capable of withstanding the forces generated during combat. This could increase the risk of weapon damage or failure at a time when males have substantial future reproductive opportunities remaining. Thus, we have learned with this study that the potential costs of early contests may consequently depend not only on an individual’s fighting ability or body condition (Hsu et al., 2006), but also on the developmental state of the weapon itself. Importantly, contest costs can include both energetic expenditure and physical damage, and attackers may themselves sustain damage while inflicting injuries on opponents (Lane & McCullough, 2025; Lane & Briffa, 2017). Nonetheless, the immediate benefits of securing territories or mating opportunities may favor early contest participation despite these risks (Smith, 1982). Localized cuticle repair may restore some mechanical strength following injury (Parle et al., 2016), raising the possibility that the consequences of weapon damage depend on both the severity of injury and the capacity for repair. Further work should examine if spines can heal, and if so, whether they regain mechanical strength and how damage and healing affect fighting behavior. A related question is whether younger males may compensate behaviorally for mechanically weaker weapons, by, for example, sneaking copulations and investing more heavily in their testes (see, e.g., Joseph et al 2018; Somjee et al. 2018).

In addition to age, we found that seasonal nutritional differences are a driver of variation in femoral spine fracture force. *N. femorata* males provided high-quality, peak-season fruit produced femoral spines that withstood substantially greater fracture forces than those of males provided early- or late-season diets, with peak-season males enduring 2.25- and 3.1-times greater fracture forces before failure than late- and early-season males, respectively. These differences are consistent with previous work showing that access to high-quality cactus fruit increases cuticle thickness and injury resistance in *N. femorata* (Greenway et al., 2026; Woodman et al., 2021). Together with our current study, these findings demonstrate that nutritional conditions can influence not only the expression of the size of sexually selected weapons, but also the mechanical properties of the structures responsible for their function.

Although we hypothesized that age and nutrition could jointly influence weapon integrity, the effect was only additive; we found no evidence for an interaction in spine failure resistance. Age and nutrition were independently associated with weapon integrity, with older males and males receiving higher-quality diets possessing spines capable of withstanding greater fracture forces. The effect of nutritional environment on weapon integrity did not detectably change across the ages examined in this study.

Our treatments were designed to be biologically relevant, reflecting three distinct dietary conditions experienced by *N. femorata* in North Central Florida. Early-season males experienced their lower-quality diet during both juvenile and adult development, whereas peak- and late-season males shared the same juvenile nutritional environment and differed only in their adult diets. The removal of a cactus fruit for our late-season males reflected late-season herbivory of ripe fruits by competitive herbivores in the environment. Differences between males raised in peak- and late-season diets are thus only due to *adult* nutritional differences. In contrast, the lower spine resistance observed in early-season males cannot be attributed solely to adult nutritional conditions but may reflect the effects of suboptimal juvenile diet as well.

While studying the effects of age and nutrition on spine fracture force, we observed a staggering variation in spine integrity overall. Across individuals, the strongest spines withstood more than 60-times the fracture force of the weakest spines. Such pronounced variation in mechanical performance within a single species suggests that weapon quality may be considerably more variable than is apparent from conventional measures of weapon size or morphology. There are few empirical examples that measure the fracture force that functionally relevant offensive weapon structures can withstand (McCullough 2014; McLain et al., 2015; Mills et al., 2016); the largest natural variation reported within a species was 3-fold difference (beetle horn; McCullough 2014), much less than seen here. Such pronounced variation in our study is likely due to our manipulation of nutrition, and results reflect the condition-dependent nature of weapon construction. Mechanically robust weapons may require substantial resources to construct or maintain, making investment in structural integrity sensitive to variable nutritional conditions. More generally, nutritional conditions influence growth, reproduction, maintenance, and survival, and nutritional needs that can shift across life stages as animals transition among development, maturity, reproduction, and senescence (Simpson & Raubenheimer, 2012). Seasonal fluctuations in resource availability could therefore generate predictable differences in weapon quality among individuals entering contests at different times of the reproductive season.

Ultimately, our findings demonstrate why weapon size alone is an incomplete measure of weapon quality. Although weapon size may correlate with biomechanical properties, the association is necessarily consistent across environmental conditions. Here, larger males, which generally possess larger hind legs (Procter et al., 2012) tended to have stronger spines, but this association substantially weakened under poor nutritional conditions. This suggests that large body size alone may not translate to mechanically superior weapons when nutritional resources are limited. Furthermore, weapon morphology may not accurately reflect structural integrity when weapons have experienced damage or subsequent repair (if applicable). Thus, differences in nutritional history, accumulated damage and potentially repair may generate substantial variation in weapon quality that is not captured by external morphological measurements alone.

Identifying this otherwise hidden variation requires measuring weapons in ways that reflect their mechanical function during contests. Although animal weapon research has traditionally emphasized overall weapon size and morphology, many functionally relevant aspects of weapon design and performance remain comparatively understudied (Palaoro & Peixoto, 2022). In *N. femorata*, males use the femoral spines to forcibly squeeze and puncture opponents, making resistance to structural failure particularly relevant to weapon function (Li & Miller, 2025; Woodman et al., 2021; Supplementary Video 1a and b). By measuring the fracture force required to cause failure of these spines, we quantified a property that is directly related to the mechanical demands imposed on weapons during combat rather than relying solely on size. Expanding the use of functionally relevant biomechanical measures across a broader diversity of taxa could improve our understanding of the selection pressures experienced by weapons and their evolutionary responses. Such measurements are particularly valuable for permanent weapons, which cannot simply be regenerated following failure and for which variation in structural integrity may have consequences that persist across entire reproductive lives (Lane & McCullough, 2025; Peixoto & Machado, 2025).

Overall, our study demonstrates that the structural integrity of a sexually selected weapon is shaped by age-dependent changes during adulthood and ecologically relevant variation in nutrition. By measuring the force required to cause failure of the specific weapon component used during contests, we reveal substantial variation in weapon performance that is not fully captured by weapon size. These findings highlight the value of incorporating functional measures of weapon performance into studies of sexual selection and suggest that age, environmental conditions, and mechanical performance should be considered together when evaluating the costs and benefits of animal weapons. These findings also emphasize that animal weapons are not static structures, but dynamic biomechanical systems whose performance depends on both adult physiological processes and environmental conditions. By linking natural nutritional variation to the mechanical performance of weapon components directly involved in combat, our results broaden current understanding of how ecology shapes the functional expression of sexually selected traits.

## Acknowledgments

We thank Alva Mihalik and Elizabeth “Grace” Bane for their dedicated assistance in insect rearing. This project was funded by NSF grant IOS 2226881 and cactus collection was permitted through The Florida Department of Agriculture and Consumer Services under letter of authorization #2025-03-005.

## Author Contributions

Christina Salerno, Walter Federle, and Christine Miller conceived the ideas and designed the methodology; Christina Salerno, Giovanna Avellar Figuerdo, and Walter Federle collected the data; Christina Salerno analyzed the data; Christina Salerno and Christine Miller led the writing of the manuscript. All authors contributed critically to the drafts and gave final approval for publication. Our study brings together an international team of researchers, including scientists based in both countries where the research was conducted and data collected. All authors were involved from the early stages of research planning and study design, ensuring that diverse perspectives and expertise were incorporated from the outset.

## Data availability statement

The data supporting the findings of this study will be archived in the Dryad Digital Repository upon acceptance of the manuscript. The corresponding DOI and full data citation will be provided in the final published article.

