## Supplementary Video 1 for "Adult nutrition influences the structural integrity of weapon spines in a fighting insect"

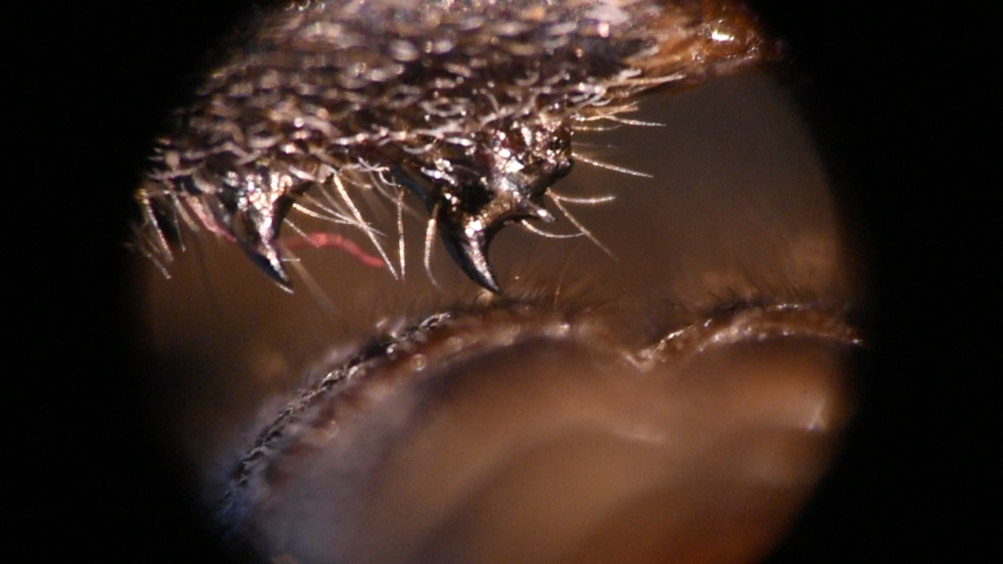

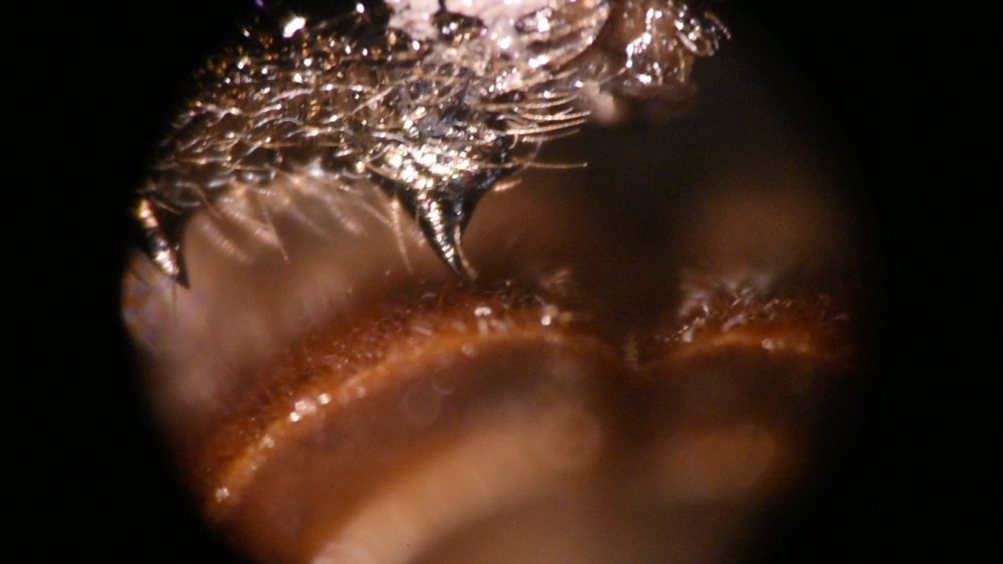

b

a

**Supplementary Video 1: a)** A spine from a male reared on high-quality diets pierces the cuticle when pressed up against the body wall of individual reared under low-quality conditions. **b)** A spine from a male reared on low-quality diets failing structurally when pressed up against the body wall of individual reared under high-quality conditions. (Double click the thumbnail and the video should play).
